# Permeability barriers and bacterial recalcitrance enable *Escherichia coli* survival in a mouse prostatitis model

**DOI:** 10.64898/2026.12.11.773260

**Authors:** Guillaume Cosson, Ariane Amoura, Yutaka Yoshii, Antoine Hamon, Sara Dion, Bruno Fantin, Molly A. Ingersoll, Agnès Lefort, Imane El Meouche

## Abstract

Understanding bacterial adaptation and antibiotic recalcitrance within *in vivo* niches is essential to elucidate persistent infection mechanisms. The prostate is a significant challenge for eradicating uropathogenic *Escherichia coli*, potentially serving as an overlooked reservoir for recurrent urinary tract infections (UTI). Here, we investigated bacterial burden, replication, and antibiotic efficacy in a male UTI mouse model, evaluating the impact of different antibiotic classes on *E. coli* survival in the prostate, bladder, and urine over nine days. We found that no treatment successfully eradicated the infection, due to limited drug diffusion and inherent antibiotic recalcitrance. Furthermore, surviving bacteria had a non-dividing phenotype. Notably, even extended treatment failed to clear highly recalcitrant strains from the prostate, and bacteria persisted in the bladder regardless of the strain profile. These findings highlight the necessity of addressing bacterial recalcitrance within the urinary tract microenvironment to improve the management of recurrent, hard to treat infections.

## INTRODUCTION

Urinary tract infections (UTIs) have been studied primarily in women, who experience them with high frequency, accounting for approximately 80-85% of diagnosed cases (*1*). However, UTIs in men, though less common, pose unique clinical challenges due to frequent prostatic involvement, advanced patient age, and a higher prevalence of comorbid conditions, all of which complicate management and contribute to a substantial healthcare and economic burden (*2*, *3*). Bacterial prostatitis, a form of UTI in men, shares microbiological overlap with bladder infections, as both the prostate and bladder are part of the urogenital tract and are commonly infected by the same pathogens (*4*). Uropathogenic *Escherichia coli* (UPEC) is the predominant etiological agent in these infections. Notably, over 7% of bacterial prostatitis cases relapse, necessitating prolonged antibiotic therapy and further exacerbating the clinical and economic impact of the disease (*5*).

In contrast to the literature available on women, data on recurrent UTI in men is limited. In UTIs, the relative contribution of recurrence due to incomplete bacterial eradication versus reinfection from external sources is incompletely understood. Both scenarios are documented: reinfection with new strains and recurrence caused by persistence of the same bacterial strain within the urinary tract (*6*, *7*). Persistent strains may establish quiescent intracellular reservoirs (QIR) in the bladder (*8–11*), which influences bacterial replication, antibiotic susceptibility, and pathogen clearance, as reported in *in vivo* and *in vitro* models.

In men, treatment failure is multifactorial, and includes poor antimicrobial penetration into the prostatic parenchyma and host-related factors such as inadequate immune responses, which make bacterial sterilization with antibiotics challenging (*12*, *13*). Consequently, recurrent UTI/prostatitis? may stem from the persistence of an intraprostatic bacterial reservoir. However, the role of the prostate as a potential bacterial reservoir is understudied, as most UTI experimental models use female mice. In a male C57BL/6 mouse UTI model, intravesical instillation leads to prostate colonization within 1 hour, with UPEC persisting in the prostate for at least 42 days (*12*, *14*). Notably, the bladder is also persistently infected in this context, and it is possible that the prostate is a reservoir for both prostatitis and cystitis (*12*). A deeper understanding of bacterial physiology and antibiotic response in the prostate is essential to elucidate the mechanisms underlying recurrent and chronic infections. Recent work using a 2D mouse stem cell-derived prostate epithelial organoid model demonstrated that UPEC attaches to, invades, and replicates within luminal prostate cells via bacterial FimH-PPAP receptor binding, supporting the existence of uropathogen-specific pathogenic mechanisms in the prostate (*15*).

Antibiotic persistence and tolerance may contribute significantly to recurrence in the prostate. These mechanisms, known as antibiotic recalcitrance (*16*), allow bacteria to temporarily survive in the presence of lethal doses of bactericidal antibiotics without a change in the minimal inhibitory concentration. Antibiotic tolerance is characterized by a slower killing rate of the initial bacterial population (*17*). Antibiotic persistence occurs when a subpopulation of bacterial cells acquires a drug-tolerant state. Both mechanisms are closely associated with the physiological state of bacterial cells and their environment (*18*). Antibiotic tolerance can develop under intermittent antibiotic exposure, thereby promoting the emergence of genetic resistance (*19*), and is linked to recurrent infections and treatment failure (*20*, *21*). For example, a prospective clinical study found that antibiotic-tolerant *E. coli* isolates, identified through a tolerance disc assay, are associated with a higher risk of recurrent *E. coli* blood stream infections (*22*). Additionally, mutations leading to high levels of antibiotic persistence emerged in patients during bloodstream infections and were observed in 36% of the relapse isolates (*23*), infections that can originate from the urinary tract. These findings underscore the potential role and the need to investigate antibiotic recalcitrance in recurrent infections (*24*).

Extraintestinal pathogenic *E. coli* (ExPEC) resides in the intestinal microbiota and can disseminate to the urinary tract (*2*). Following the urinary tract colonization, ExPEC are thought to ascend through the urethra, infect the bladder and/or the prostate. Overall, during a single infection, *E. coli* can colonize multiple anatomical niches with distinct physicochemical and immunological environments (*14*, *25*). To characterize bacterial cell division and antibiotic response during UTI in male mice, we measured bacterial burden and replication status up to 9 days post-infection. We evaluated the impact of multiple antibiotic classes - fluoroquinolones, fosfomycin, and third-generation cephalosporins - on bacterial survival in the prostate, bladder, and urine. Notably, no treatment fully eradicated *E. coli* from these infection sites. Bacteria that survived after antibiotic treatment were mainly non-dividing in the prostate, bladder, and urine. Antibiotic diffusion in the prostate and bladder, along with bacterial recalcitrance, were the primary factors limiting bacterial eradication. Antibiotic efficacy in the prostate correlated with the *in vitro* survival profile of the strain, in which longer treatment durations were required to eliminate bacterial cells. However, even extended *in vivo* treatment failed to eradicate a highly recalcitrant strain in the prostate. Additionally, for both susceptible and recalcitrant strains, bacteria in the bladder were not fully eradicated despite prolonged antibiotic regimens. Overall, our findings demonstrate how both the microenvironment and strain characteristics broadly influence UTI dynamics and antibiotic response in the male urinary tract.

## RESULTS

### Most bacteria in the prostate and bladder are non-dividing at four days post-infection

To monitor infection kinetics and bacterial division during UTI in male mice, we used the uropathogenic strain UTI89 carrying a division status reporter (UTI89+TM) (*25*). This reporter, previously used in our laboratory in a female CBA/J pyelonephritis model, consists of a bistable genetic toggle switch derived from the λ phage cI/Cro regulatory module. Upon exposure to anhydrotetracycline (ATC), actively dividing bacteria progressively dilute the cI repressor over three to four cell divisions, enabling LacZ expression (LacZ+). Importantly, the LacZ+ state is maintained after ATC withdrawal, providing a record of bacterial division at the time of exposure. By contrast, bacteria that are not replicating during ATC treatment remain LacZ-. Eight-week-old male C57BL/6 mice were intravesically inoculated with 10^7^ CFU and administered ATC twice 24 hours and 16 hours before sacrifice (*26*). Bacterial counts were measured at D1, D2, D4, D6, and D9 post-infection by plating urine or homogenized bladders and prostates on X-gal-containing plates and counting blue (dividing) and white (non-dividing) colonies.

Following bacterial instillation, infection levels peaked at approximately 10^6^-10^7^ CFU/organ or mL in the prostate, bladder and urine, between D1 and D2, similar to that reported previously (*12*) (Figure 1A). In the prostate, cell division slowed from D2 post-infection, from around 90% at D1 to 32% at D2 and to 7% at D4 (Figure 1B). At D4 and D6, bacterial division and bacterial load declined sharply in the prostate, bladder, and urine. Bacterial kinetics in the urine were comparable to the prostate with a decrease in percentage of dividing bacteria from ≈ 68% at D2 to 28% at D4. However, greater heterogeneity in cell division was observed in the urine (Figure 1B). In the bladder, bacteria continued to actively divide at D2 (≈ 72%), but similar to the pyelonephritis model in female CBA/J mice, division halted by D4 (8% of bacteria dividing) and was associated with a significant reduction in bacterial loads (Figure 1). Starting from D9, a resumption of bacterial division was observed in some mice, in prostate, bladder, and urine. Kidney infection was not analyzed in this model because C57BL/6 mice do not have vesicoureteral reflux, and are more resistance to renal infection (*27*).

**Figure 1:**
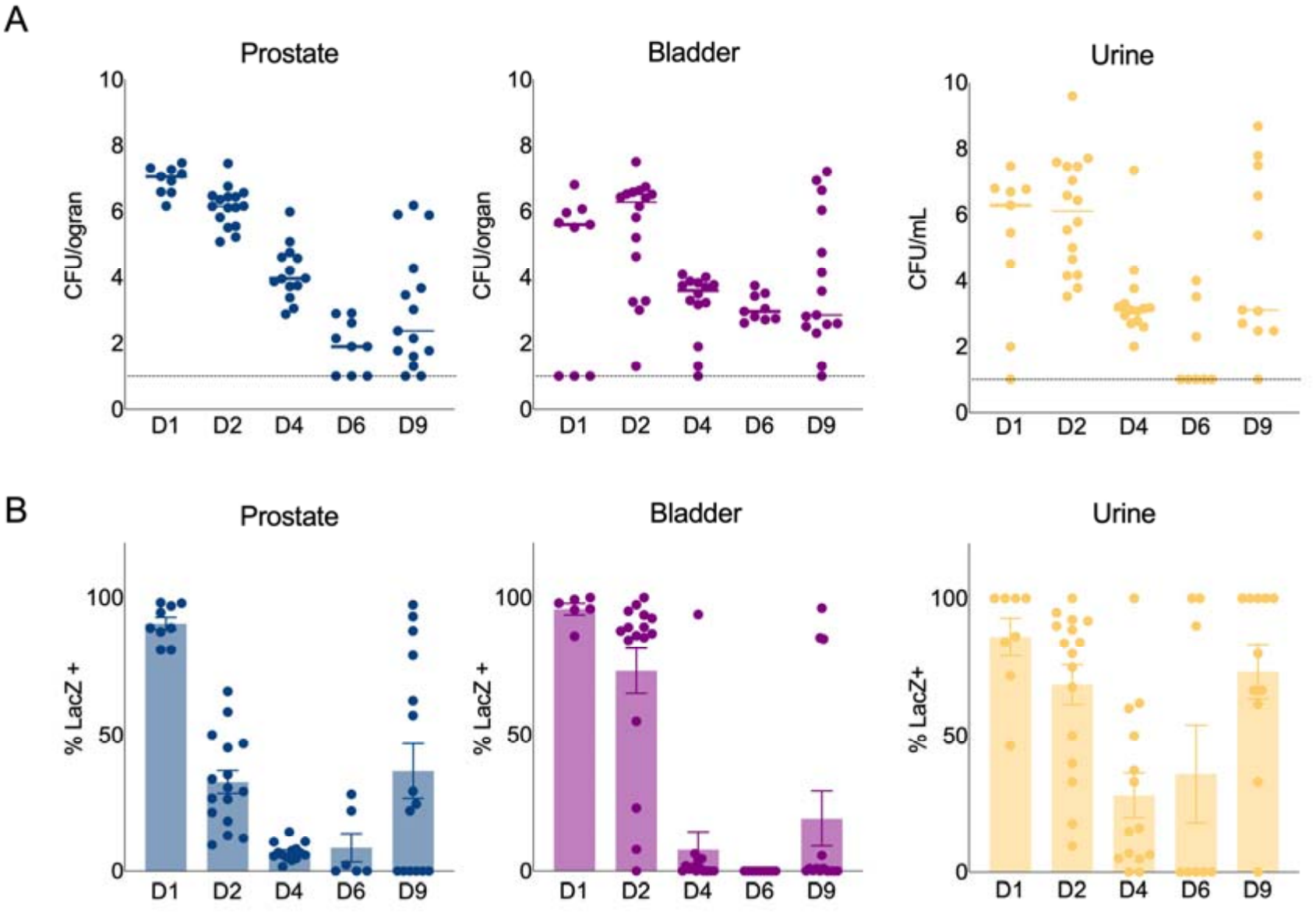
Bacterial cell division in the prostate, bladder, and urine in male mice. (A) Bacterial counts in the prostate, bladder and urine in C57BL/6 male mice infected with 10^7^ CFU UTI89+TM. Data are pooled from at least two independent experiments, n > 3 mice per experiment. Bacterial counts are plotted on the ordinate (means and bars are SEM). Each dot represents one mouse. The dotted line indicates the detection limit (1 colony per 100 µL). (B) Percentage of LacZ+ (dividing) bacteria in the infected prostate, bladder, and urine. In each non-sterile organ or urine, the number of total dividing (LacZ+) and non-dividing (LacZ-) bacteria was counted then the percentage of LacZ+ bacteria was calculated.

### Standard antibiotic treatment fails to decrease bacterial counts in prostate, bladder, and urine

We next characterized the *in vivo* response of UTI89+TM to antibiotic treatment in infected male mice to correlate treatment efficacy with bacterial cell division status. UTI89+TM is susceptible to all antibiotics used here: ciprofloxacin, delafloxacin (quinolones), fosfomycin (phosphonic acid derivative), and cefotaxime (β-lactam) (*25*). We chose to add delafloxacin to our panel of antibiotics because of its better efficacy on stationary phase bacteria (*25*). Cefotaxime, a β-lactam antibiotic, is commonly used as first-line empirical treatment for febrile UTI in men (*28*). Fluoroquinolones, including ciprofloxacin, are the preferred treatment for prostatitis because of their favorable pharmacokinetic properties and excellent prostatic penetration, reaching concentrations up to two-fold higher than those measured in serum (*28*). Fosfomycin is widely prescribed for localized UTI (*29*) because of its prolonged activity against a broad range of *E. coli* strains, including extended-spectrum β-lactamase (ESBL)-producing isolates, and its limited impact on the gut microbiota (*30*). Notably, fosfomycin exhibits reasonable intraprostatic concentrations (*30*).

A subset of mice was infected with UTI89+TM and treated with antibiotics for 24h or 48h following a regimen adapted from our pyelonephritis model (*25*). Mice treated with antibiotics were all scarified on D4. Untreated control mice were sacrificed on D2 post-infection (pre-treatment) or D4 post-infection (post-treatment) to establish bacterial burden and cell division status (Figure 2A). This experimental design accounts for the natural decline in bacterial loads resulting from spontaneous clearance and host immune responses. Unexpectedly, none of the antibiotics tested significantly reduced bacterial burdens in the prostate, bladder, or urine of infected male mice compared with untreated controls at the end of treatment (Figure 2A). This observation was particularly striking given the favorable pharmacological profiles of the antibiotics evaluated (*13*, *30*).

**Figure 2:**
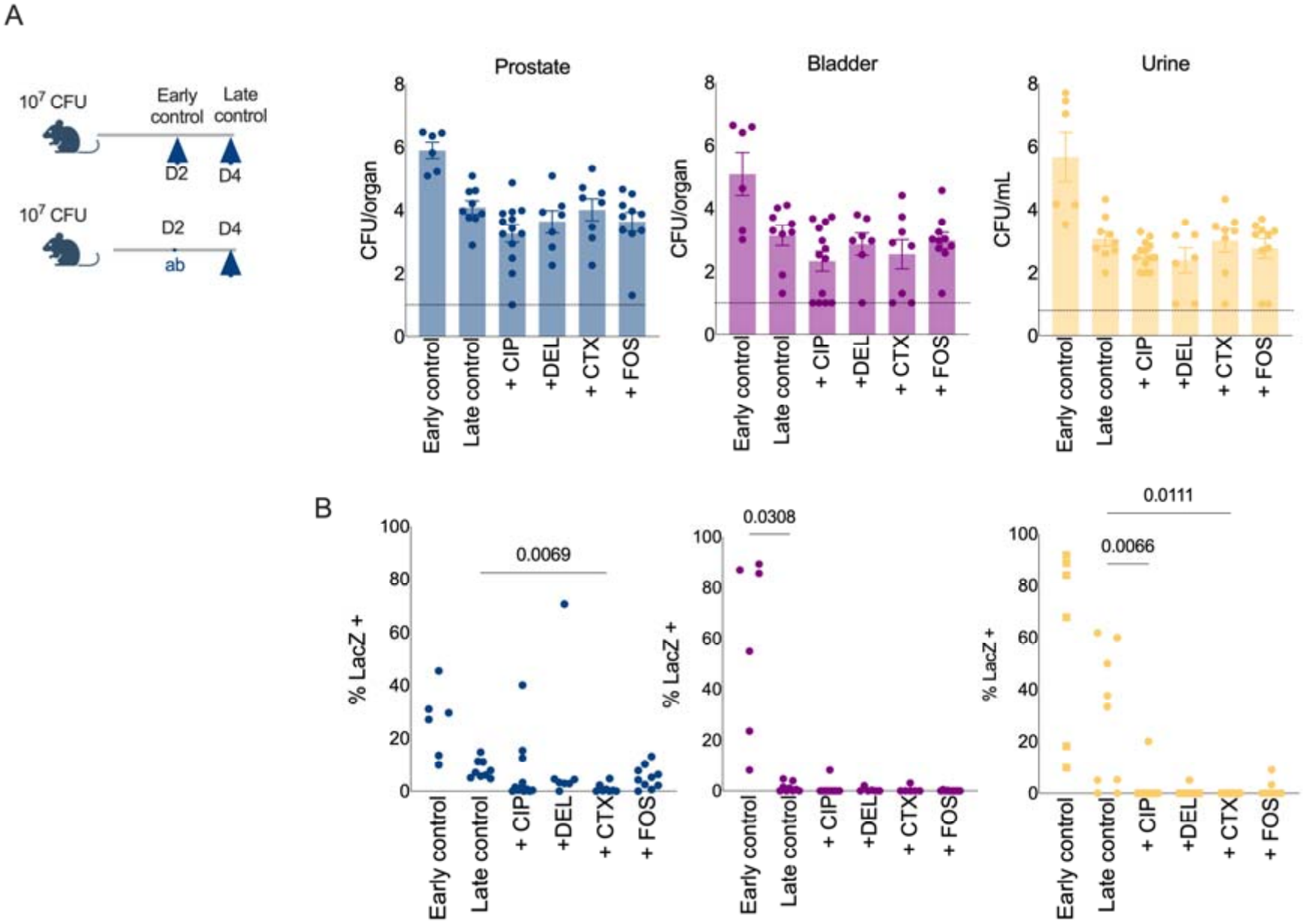
Antibiotics fail to eradicate bacteria in the prostate, bladder, and urine of male mice and enrich for non-dividing cells. (A) Schematic of the experimental design. Eight-week-old male C57BL/6 mice were infected with 10^7^ CFU of UTI89+TM. One group of mice was sacrificed before the start of treatment (Early control), and a second group of mice was sacrificed at the end of antibiotic treatment (Late control). Mice were treated with ciprofloxacin, delafloxacin, cefotaxime, or fosfomycin. Bacterial loads were determined in the prostate, bladder, and urine of untreated and treated mice. Each dot represents one mouse. Dotted lines represent the limit of detection (1 colony per 100 µL). Significance relative to late controls were determined using a Kruskal-Wallis test followed by Dunn’s multiple-comparisons test. N ≥ 6 from at least 2 experiments. (B) Percentage of LacZ+ bacteria in the prostate, bladders and urine of control and treated mice. In each non-sterile organ or urine, the numbers of LacZ+ (dividing) and LacZ- (non-dividing) bacteria were counted and the percentage of LacZ+ bacteria was calculated. Only p-values <0.05 are shown. Significance relative to late controls were determined using Kruskal-Wallis followed by Dunn’s multiple-comparisons test. Statistical comparisons were made between each different condition and late controls to account for clearance occurring in the absence of antibiotics.

Across all antibiotic treatments, the surviving bacterial populations were predominantly LacZ negative, indicating that surviving cells are not actively dividing (Figure 2B). Of note, antimicrobial susceptibility testing on a three LacZ- white colonies and three LacZ+ blue colonies (if present) per organ confirmed that recovered clones remained fully susceptible *in vitro* to the corresponding antibiotics, ruling out the emergence of genetic resistant mutants as an explanation for observed treatment failure in these conditions.

### Limited antibiotic penetration impedes eradication of prostate and bladder reservoirs

While pharmacokinetic studies provide insights into antibiotic penetration within the prostatic and bladder parenchyma, they cannot determine whether sufficient drug exposure is achieved at the level of the bacterial microenvironment. This distinction is especially important for intracellular pathogens and bacteria protected by mucosal barriers or biofilm structures (*8*, *31*). To investigate this barrier function, we performed an *ex vivo* antibiotic exposure assay using Triton X-100 to permeabilize the tissues. We assessed bacterial survival in intact prostates and bladders (without homogenization) and compared it with bacterial survival in prostate and bladder homogenates (Figure 3A, B). Prostates and bladders were collected from mice 2 days post-infection with UTI89+TM and incubated with antibiotics. In Figure 3A, intact organs were incubated for 4 hours with at least 10X the minimal inhibitory concentration (MIC) of antibiotics and in Figure 3B, organs were homogenized and incubated with at least 10X MIC of antibiotics in the presence of Triton X-100, a membrane-permeabilizing agent. In both the prostate and bladder, antibiotic treatment significantly reduced bacterial loads after organ homogenization. Nevertheless, complete eradication was not achieved during the incubation period, even in homogenates, highlighting the combined influence of tissue permeability barriers and bacterial recalcitrance to antibiotics. Notably, incubation of intact organs with delafloxacin led to a pronounced reduction in bacterial survival, indicating better tissue penetration (Figure 3A). A better antibacterial efficacy is also suggested by Figure 3B where we observed a significantly higher proportion of sterile samples (50% in delafloxain vs. 0% in presence of ciprofloxacin; p = 0.0025 using two-sided Fisher’s exact test).

**Figure 3:**
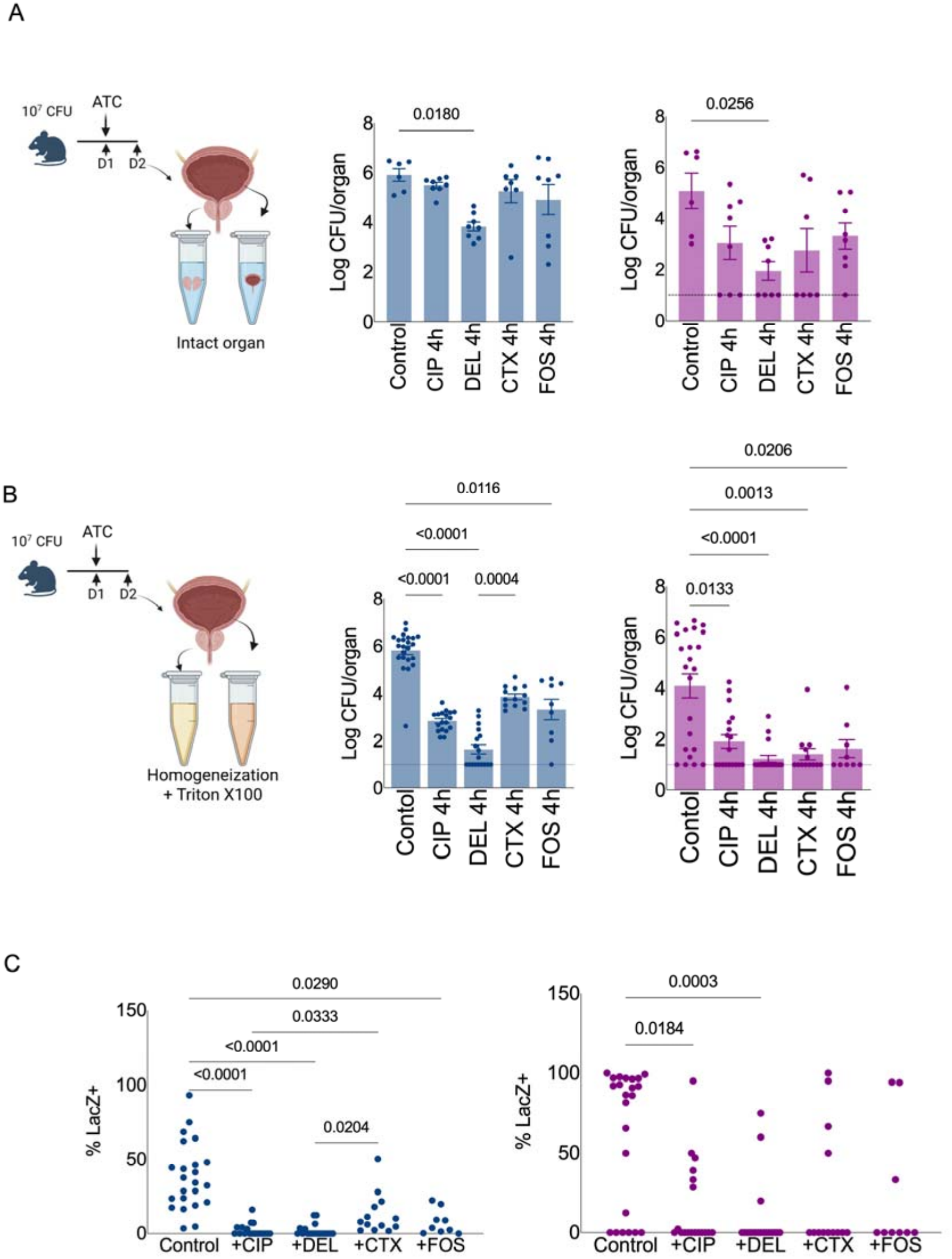
Bacterial recalcitrance and poor drug penetration sustain prostatic and bladder reservoirs. (A) Eight-week-old male C57BL/6 mice were infected with 10^7^ CFU of UTI89+TM and sacrificed at D2. Prostates (Blue) and bladders (Purple) were plated for initial total CFU (control) or incubated in saline with ciprofloxacin, delafloxacin, cefotaxime or fosfomycin for 4h, and CFU were determined. (B) Eight-week-old male C57BL/6 mice were infected with 10^7^ CFU of UTI89+TM and sacrificed at D2. Prostates and bladders were homogenized in saline + 0.025% Triton X-100. These homogenates were sampled to determine initial total CFU (control), then treated with ciprofloxacin, delafloxacin, cefotaxime or fosfomycin for 4h, and CFU were determined. Lines are means and bars are SEM. N ≥ 7 from ≥ 2 experiments. Black dotted lines represent the limit of detection (1 colony per 100 µL). (C) In each non-sterile organ from B, the number of dividing and non-dividing bacteria was counted, and the percentage of LacZ+ (dividing) bacteria was calculated. Kruskal-Wallis followed by Dunn’s multiple-comparisons test was performed using GraphPad Prism and p-values <0.05 are shown.

Interestingly, bacteria that survived were non dividing (Figure 3C) as ATC was administered *in vivo* before organ homogenization and antibiotic exposure, suggesting that antibiotic treatment fails to kill these non-dividing cells. Of note, exposure of homogenates with Triton alone at the concentration used here did not affect UTI89 survival (Figure S1).

**Figure S1:**
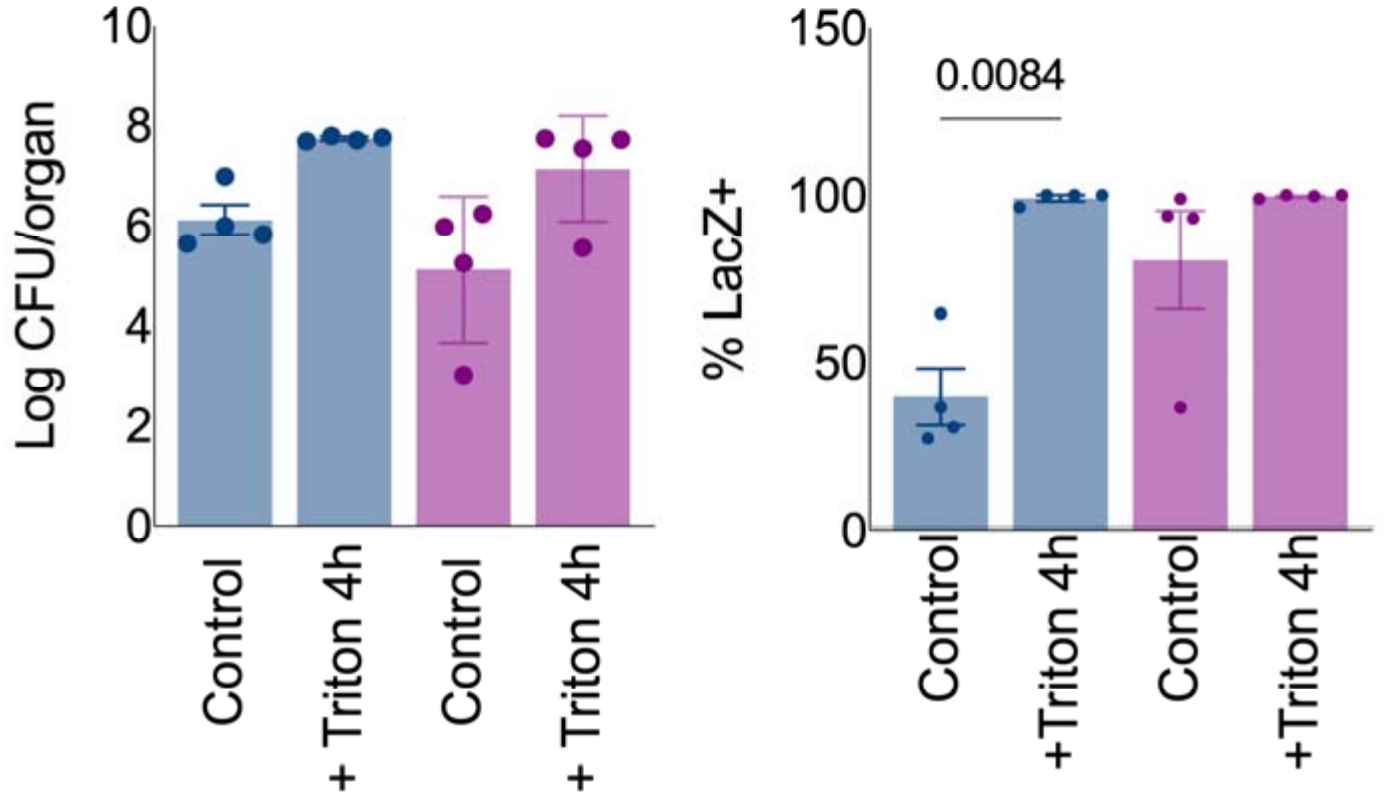
Triton X-100 at 0.025% does not affect UTI89 survival. Eight-week-old male C57BL/6 mice were infected with 10^7^ CFU of UTI89+TM and sacrificed at D2. Prostates and bladders were homogenized. Initial total CFU were determined (control). These homogenates were incubated with 0.025% Triton X-100 for 4h and CFU were determined. Lines are means and bars are SEM. N =4 from one experiment. The number of dividing and non-dividing bacteria was counted, and the percentage of LacZ+ (dividing) bacteria was calculated. Kruskal-Wallis followed by Dunn’s multiple-comparisons test was performed and p-values <0.05 are represented.

### Bacterial recalcitrance in permeabilized prostates and bladders

Antibiotic recalcitrance enables cells to transiently survive antibiotic treatment by entering a dormant-like physiological state. As a result, antibiotic-mediated killing typically follows biphasic kinetics, with rapid elimination of susceptible cells followed by the persistence of a surviving subpopulation enriched in persisters. Given the heterogeneous nature of persister cells, we determined whether bacteria persisting within the bladder and prostate display transient or more sustained tolerance to antibiotic exposure (*32*). To address this question, mice were infected with 10 UTI89+TM and tissues were collected at D2 post-infection. Prostates and bladders homogenized in the presence of Triton-X100 were then exposed to at least 10X the MIC of ciprofloxacin or cefotaxime for 24 hours. Notably, prolonged ciprofloxacin and cefotaxime treatment almost entirely sterilized prostates and bladders infected with UTI89+TM compared with 4 hours exposure (Figure 4A compared to Figure 3B), indicating that nearly all bacteria remain susceptible to prolonged antibiotic challenge. 24-hour incubation of intact organs infected with UTI89+TM in the presence of ciprofloxacin significantly reduced bacterial survival, although the reduction was less pronounced than in organ homogenates, indicating the importance of antibiotic penetration in killing bacteria (Figure S2).

**Figure 4:**
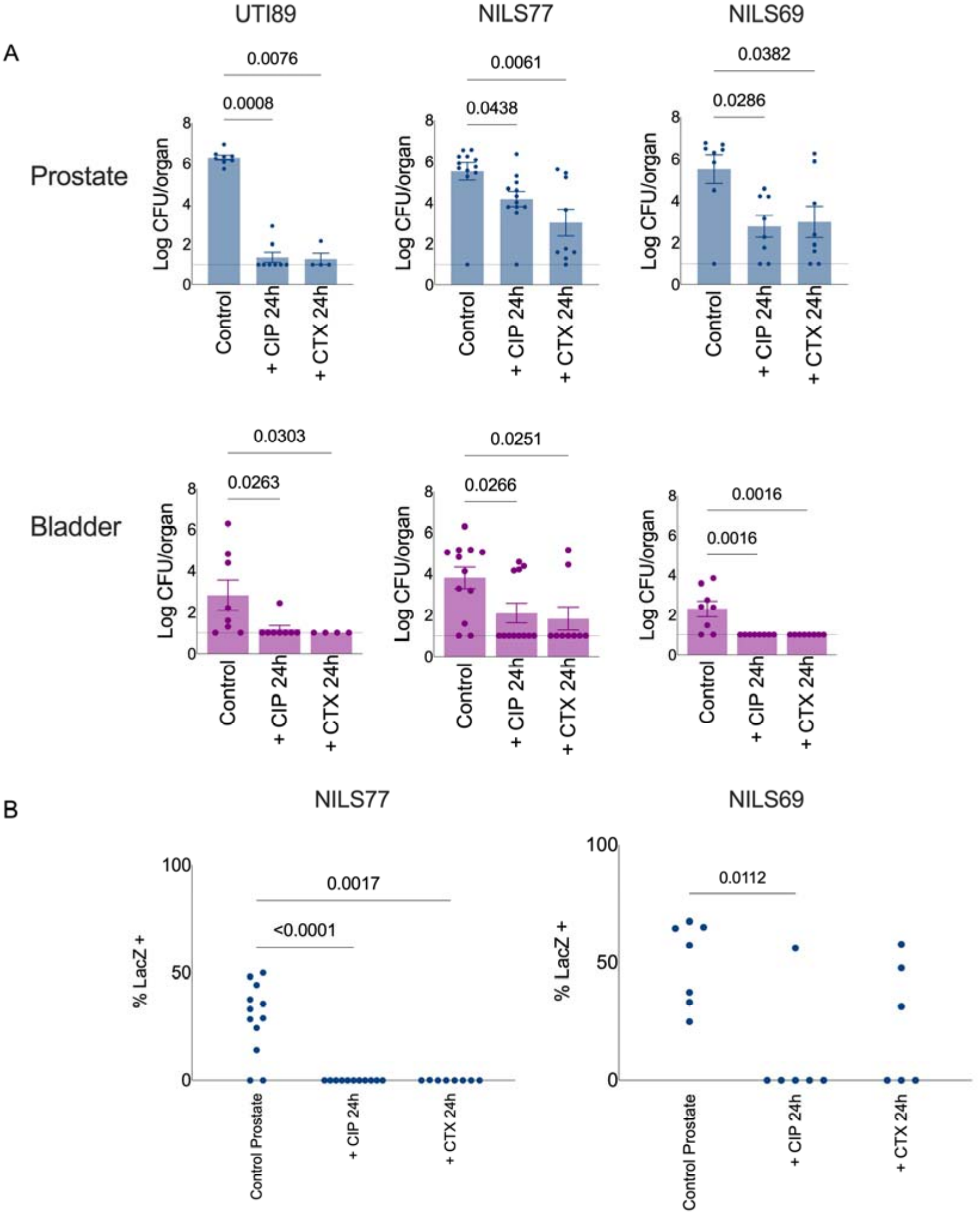
Recalcitrant strains are less killed with antibiotics in permeabilized prostates and bladders. (A) Eight-week-old male C57BL/6 mice were infected with 10^7^ CFU of UTI89+TM, NILS 77+TM, or NILS 69+TM and sacrificed at D2. Prostates and bladders were homogenized in saline + 0.025% Triton X-100. Initial total CFU were determined (control). These homogenates were sampled, treated with ciprofloxacin and cefotaxime for 4 and 24 hours, and CFU were determined. Lines are means and bars are SEM. N ≥ 4 from at least two experiments. Black dotted lines represent the limit of detection (1 colony per 100 µL). (B) In non-sterile prostates, the number of dividing and non-dividing bacteria was counted, and the percentage of LacZ+ (dividing) bacteria was calculated. Kruskal-Wallis followed by Dunn’s multiple-comparisons test was performed and p-values <0.05 are represented.

To assess the relevance of antibiotic recalcitrance across distinct infection niches *in vivo*, we investigated whether pre-existing tolerance and persistence phenotypes observed in clinical isolates *in vitro* correlated with bacterial survival in infected male mice. We selected two antibiotic-susceptible clinical isolates with elevated recalcitrance levels compared to UTI89 *in vitro*: the NILS77:B2 phylogroup, ST7344, O158:H34, and the NILS69 B2 phylogroup, ST7340, Oneg:H4. These strains have enhanced survival following ciprofloxacin exposure both *in vitro* and in a mouse pyelonephritis model without resistance (*25*). To determine whether these recalcitrance phenotypes were maintained in infected tissues, prostates and bladders infected with NILS77+TM or NILS69+TM were collected, homogenized, and treated with Triton X-100 in combination with ciprofloxacin or cefotaxime for 24 hours. Remarkably, both antibiotic treatments failed to significantly reduce bacterial burdens in prostate samples compared to UTI89 (Figure 4A). By contrast, bacterial survival was markedly lower in bladder-derived samples from the NILS69 infected mice (Figure 4A). Additionally, higher numbers of sterile bladders compared to sterile prostates were observed after 24-hour ciprofloxacin and cefotaxime treatment respectively (8/12 vs 1/12 for the NILS77, p = 0.027; 8/8 vs 2/8 for the NILS69, p = 0.007 (Fisher’s exact test)) and (7/9 vs 1/9 for the NILS77, p = 0.015; 8/8 vs 2/8 for the NILS69, p = 0.007 (Fisher’s exact test)). This difference in the number of sterile organs may reflect differences in recalcitrant states and/or the lower bacterial loads initially recovered notably in the case of bladders infected with NILS69. Analysis of the replication status of cells surviving in non-sterile prostates infected with NILS77 and NILS69 revealed an enrichment of non-dividing cells (Figure 4B).

Interestingly, NILS69 cells surviving cefotaxime treatment in non-sterile prostates exhibited a dividing phenotype in 50% of observed cases. Taken together, these results underscore the role of persistent phenotypes in facilitating bacterial survival during antibiotic exposure within specific host niches.

As demonstrated by UTI89, 24-hour incubation of intact organs infected with NILS77 in the presence of ciprofloxacin resulted in a significant, though modest, reduction in bacterial survival compared to organ homogenates. This suggests that inherent bacterial recalcitrance, notably in the prostate, plays a critical role alongside permeability barrier (Figure S2).

**Figure S2:**
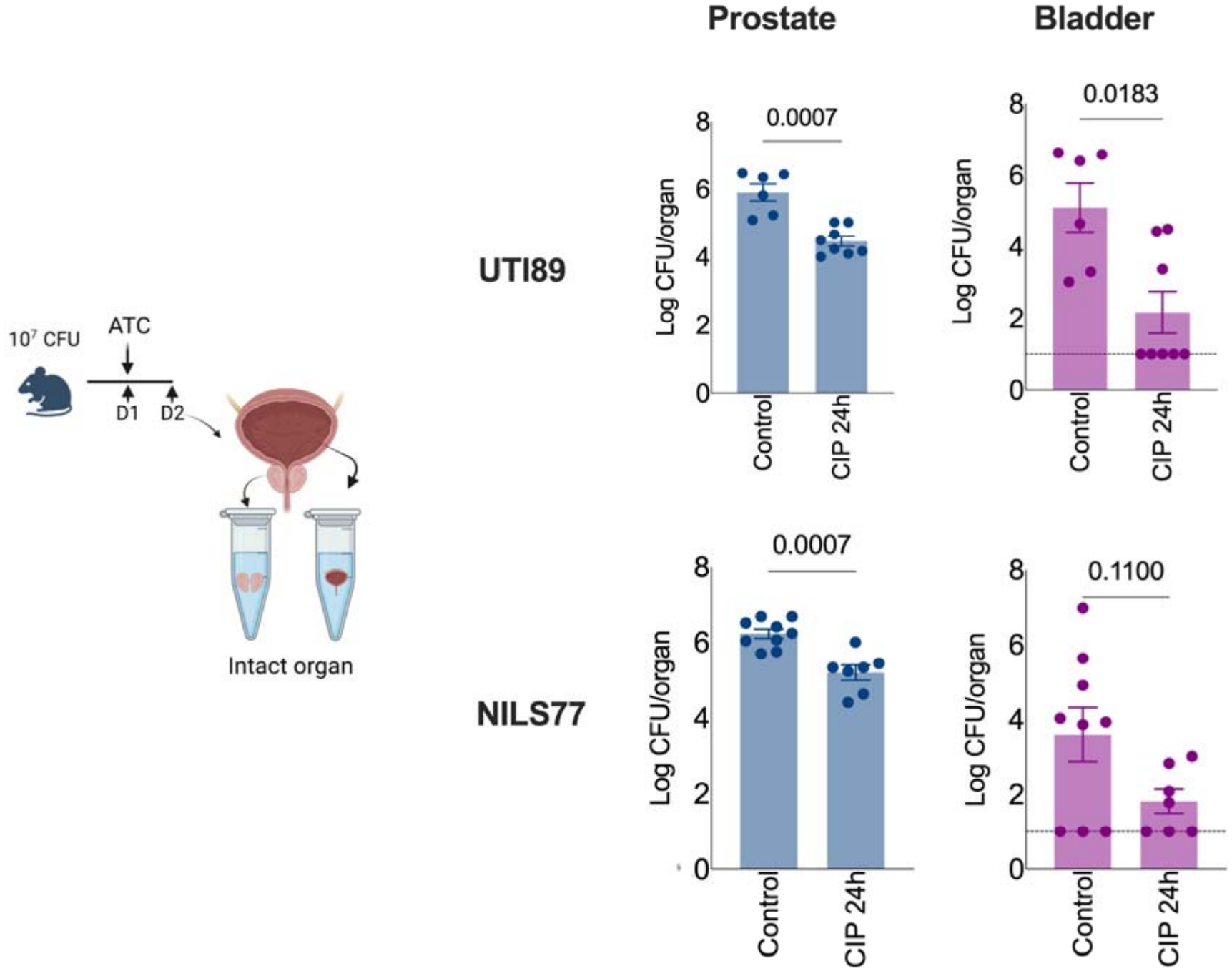
Poor drug penetration sustains the UTI89 and NILS77 prostatic and bladder reservoirs after 24h of incubation with ciprofloxacin. (A) Eight-week-old male C57Bl6 mice were infected with 10^7^ CFU of the UTI89 +TM or NILS77+TM strain and sacrificed at D2. Prostates (Blue) and bladders (Purple) were plated for initial total CFU (control) or incubated in saline with ciprofloxacin for 24 h, and CFUs were determined. Lines are means and bars are SEM. N ≥ 6 from 2 experiments. Black dotted lines represent the limit of detection (1 colony per 100 µL). Mann Whitney test was performed and p-values <0.05 are represented.

### Differential efficacy of prolonged antibiotics: strain-dependent prostate sterilization vs. persistent bladder reservoirs

Given that current recommendations for prostatitis treatment emphasize prolonged antibiotic therapy to maximize therapeutic success (*28*), we hypothesized that the limited efficacy of the standard regimen in our model might reflect an insufficient duration of treatment. To test this possibility, infected mice were treated with ciprofloxacin for 7 days rather than 2 days. Extended treatment substantially reduced bacterial burdens in prostates infected with UTI89+TM and resulted in complete sterilization in (10/12) mice (Figure 5A). By contrast, eradication was not achieved in mice infected with the NILS77+TM strain, in which a residual bacterial population persisted despite prolonged therapy (Figure 5A). Surviving UTI89+TM and NILS77+TM cells were consistently not dividing after antibiotic treatment (Figure 5B). Importantly, despite this long treatment, we could not eradicate bacteria in the bladders infected with either *E. coli* strain (Figure 5A). These findings are consistent with clinical observations in humans (*33*), in which prolonged antibiotic therapy is often be required for infection control, but they also highlight the difficulty of accessing the bladder niche, independently of the strain. Taken together, these findings identify strain recalcitrance profile as a determinant of survival during antibiotic exposure in the prostate and support the bladder as a comparatively restrictive niche that limits bacterial survival independently of the infecting strain as shown in female models (*8*, *25*, *34*).

**Figure 5:**
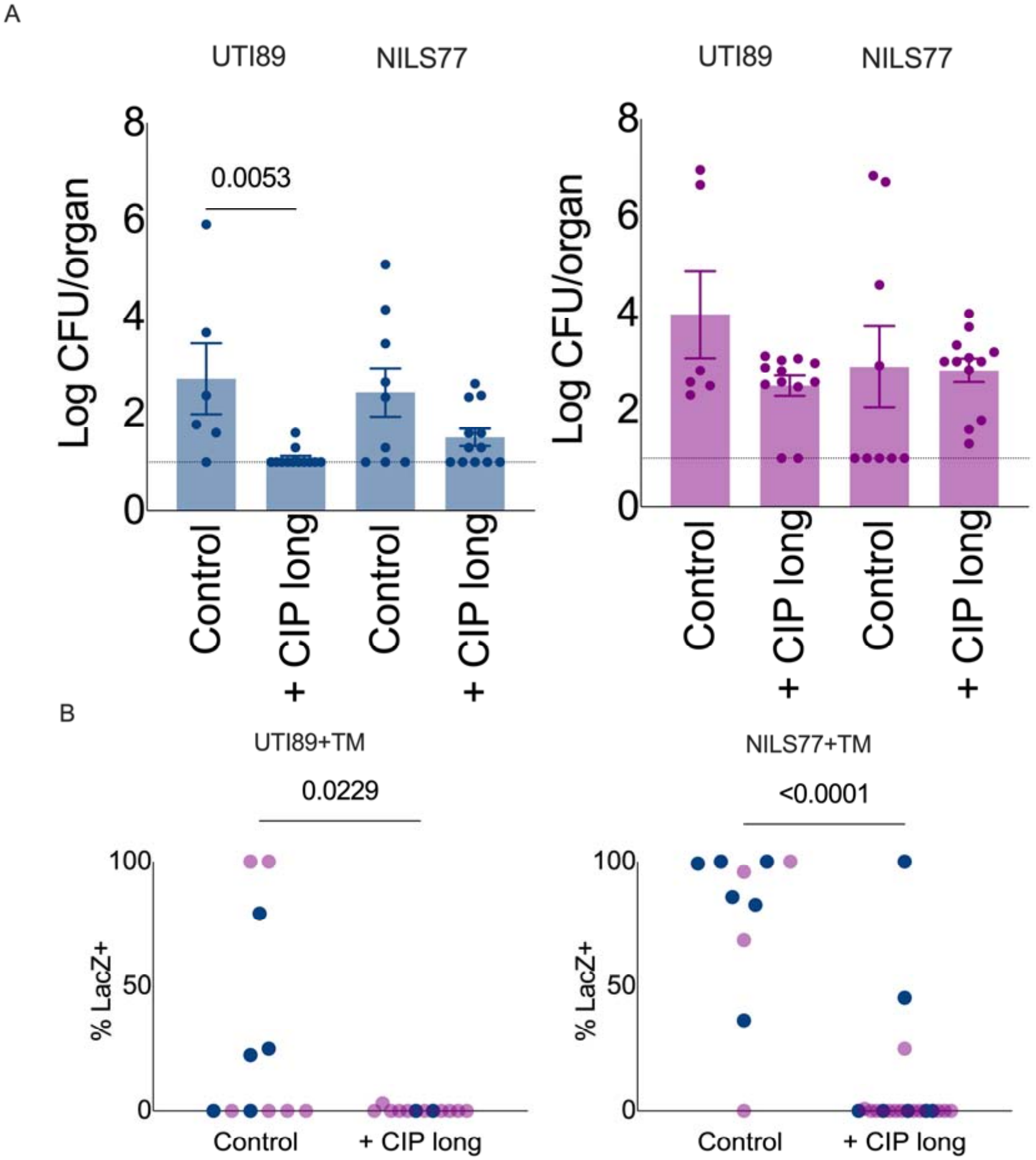
Antibiotic recalcitrance and barrier permeability are two key niche-specific determinants for long-term survival to antibiotics *in vivo*. (A) Eight-week-old male C57BL/6 mice were infected with 10^7^ CFU of the UTI89+TM or the NILS77+TM strain. One group of untreated mice was sacrificed at D9, the end of antibiotic treatment (control). Mice were treated with ciprofloxacin for 7 days. Bacterial loads were determined in the prostates and bladders of untreated and treated mice. Each dot represents one mouse. Lines are means and bars are SEM. Dotted lines represent the limit of detection (1 colony per 100 µL). Kruskal-Wallis followed by Dunn’s multiple-comparisons test was performed and p-values <0.05 are represented. N= 6 to 12 from at least 2 experiments. (B) Percentage of LacZ+ bacteria in the prostate (blue) and bladders (purple) of control and treated mice. In each non-sterile organ, the number of dividing and non-dividing bacteria was counted, and the percentage of LacZ+ bacteria was calculated. Significance was determined using the Mann-Whitney test. Only p-values <0.05 are represented. Statistical comparisons were made between each different condition and late controls to account for bacterial clearance not attributable to antibiotics.

## DISCUSSION

Bacterial prostatitis can significantly reduce quality of life, and is associated with non-negligible mortality rates observed in elderly patients (4.3%) (*5*, *35*). Understanding bacterial physiology and antibiotic response *in vivo* in different niches, such as the prostate, is crucial to improve care. In this study, we employed a synthetic biology approach in a mouse model of UTI using male C57BL/6 mice to analyze heterogeneity in bacterial division across different anatomical sites over time. This reporter was used in a pyelonephritis model in female CBA/J mice and keeps a memory of division events that occurr in mice when the circuit is triggered (*25*). This allowed us to quantify the fraction of bacteria actively dividing at different time points over the course of infection, during, and after antibiotic treatment. Upon infection, we observed an initial phase of active division and then most bacteria in the bladders and prostates of infected mice ceased dividing within 48 hours post-infection. This non-dividing state, coupled with limited antibiotic penetration to bacteria in prostates and bladders, likely contributes to the persistence of infection despite *in vitro* sensitivity to antibiotics. Incomplete bacterial eradication in infected male mice was observed in urine samples as well. This differed from the antibiotic response seen in urine from female mice (*25*). Sex-based differences in UTI outcomes result from variations in immune cell recruitment as well as hormonal influences, including testosterone (*14*).

While previous research has primarily examined antibiotic diffusion within the prostate parenchyma, little attention has been paid to direct bacterial-antibiotic interactions (*13*, *36*). Our findings showed experimentally that the prostate, like the bladder, possesses a barrier effect that can be a key player in bacterial eradication with commonly used antibiotics. UPEC can form biofilm-like structures during UTI (*37*). Notably, isolates associated with prostatitis exhibit a greater in-vitro biofilm-forming capacity than isolates obtained from patients with cystitis or pyelonephritis (*38*, *39*). Increased biofilm production is associated with poorer clinical outcomes in affected patients (*40*). Within these biofilms, a substantial proportion of bacteria may enter a dormant state (*41*).

Delafloxacin is an attractive candidate for the treatment of biofilm-associated prostatitis because of its anti-biofilm activity (*42*) and its ability to retain activity against stationary-phase bacteria and under acidic conditions (*25*). In our *ex vivo* model, delafloxacin demonstrated better bacterial eradication relative to the control compared to other antibiotics, suggesting that further investigation is warranted to determine if it can be optimized for recalcitrant prostatitis populations (*43*).

Interest in fosfomycin for the treatment of recurrent prostatitis has grown in recent years, and its potential advantage in acute bacterial prostatitis is currently under investigation (*44*). Fosfomycin did not significantly reduce bacterial burdens at any of the infected sites in our study. However, given the challenge posed by limited barrier permeability and the ability of fosfomycin to maintain sustained tissue concentrations (*45*), longer treatment regimens should be evaluated to better define the comparative efficacy of available antibiotics and their ability to prevent recurrences (*44*).

Overall, antibiotic selection is a key determinant of recurrence risk, which is lower with fluoroquinolones and third-generation cephalosporins than with cotrimoxazole or oral β-lactams (*5*). Similarly, in UTI in men, the impact of short and longer treatment courses on the risk of recurrence is under active investigation (*33*, *46*, *47*). Prolonged treatment in our study eradicated UTI89+TM, but not NILS77+TM, from the prostate and failed to eradicate bacteria from the bladder independently of the strain. Although treatment duration cannot be directly extrapolated from mice to humans, these findings suggest that prolonged treatment can facilitate bacterial eradication from the prostate in a strain-dependent manner. Additionally, this highlights the potentially overlooked role of the *in vitro* recalcitrance profile of a given strain in driving recurrence, while also underscoring the complexity of varying niche accessibility during a single infection episode.

In conclusion, this study advances our understanding of the pathophysiology of male UTI in mice, regarding bacterial cell division and the observed lack of response to antibiotic therapy. Our findings identify the prostate as a bacterial sanctuary, with a dual protective mechanism: a barrier effect that limits antibiotic penetration and a non-replicative bacterial state within the prostate microenvironment that fosters antibiotic recalcitrance. This research underscores the need for targeted therapies that address both bacterial recalcitrance, barrier permeability and supports the development of anti-persister therapeutic strategies (*48*).

## MATERIALS AND METHODS

### Bacterial strains

*In vitro* and *in vivo* experiments were performed using the *E. coli* UTI89+TM, NILS 69+TM and NILS 77+TM strains (all sensitive to ciprofloxacin, cefotaxime, delafloxacin and fosfomycin (*25*)). These strains were previously engineered to introduce the trigger and memory elements of a bacterial division reporter system (*25*). This system, initially developed by Kotula & al. (*49*), consists of two elements: a Trigger and a Memory. The trigger element is the *tetA* promoter upstream of a second copy of *cro*. The cI protein is expressed in the ‘‘off’’ state, inhibiting the expression of Cro and LacZ. Anhydrotetracycline (ATC) exposure causes an increase in Cro expression, which in turn represses cI, ultimately de-repressing *cro* and allowing expression of LacZ, thereby changing the cell from the LacZ- to LacZ+ phenotype. If the cell is dividing, the cI protein will be diluted (8- to 16-fold, requiring about 3-4 cell divisions), resulting in Cro expression from the cI/Cro toggle switch. Cell that are not dividing at the time of ATC exposure remain LacZ-. The system retains the LacZ+/LacZ- phenotype even after ATC withdrawal, thus encoding a “memory” of division at the time of exposure.

### Male mouse model

All animal experiments were carried out in accordance with the legal and ethical guidelines defined by the French Ministry of Research (APAFIS #44470). All animals were housed in regulation cages and given free access to water and food. Eight-week-old male C57BL/6 mice, were infected transurethrally using the method described by Zychlinsky Scharff *et al* (*26*). Bacterial inocula were obtained by overnight incubation in Luria-Bertani medium. This culture was then centrifuged (8000 rpm for 8 minutes à 8°C). Pellets were re-suspended in 4 mL of sterile saline then diluted 1:10 to a final inoculum of 10^8^ CFU/mL. After general anesthesia (with an intraperitoneal administration of 100 mg/kg of body weight of ketamine and 10 mg/kg xylazine), 50 µL (10^7^ CFU) of the different strains (UTI89+TM, NILS 69+TM and NILS 77+TM) were instilled into the bladder through a urethral catheter.

### Antibiotic susceptibility of surviving colonies

Experiments were performed in Mueller Hinton (MH) medium, supplemented with agar for solid cultures. To assess the emergence of resistance following *in vivo* experiments, antibiograms were performed on surviving colonies (three blue and three white colonies per organ). Individual colonies were grown overnight, adjusted to a 0.5 McFarland standard, and spread onto MH agar plates using a sterile cotton swab. Antibiotic disks containing ciprofloxacin (5 μg), cefotaxime (5 μg), or fosfomycin (200 μg) were applied to the agar surface. After 24 hours of incubation, inhibition zone diameters were measured and interpreted according to EUCAST breakpoints to determine bacterial susceptibility.

### *In vivo* antibiotic treatment

Mice were inoculated with the UTI89+TM and the NILS77+TM. Two days post-infection (D2), mice were treated subcutaneously with 10 mg/kg of ciprofloxacin twice a day for 48 hours, 100 mg/kg of cefotaxime every 6 hours over 24 hours, 100 mg/kg of fosfomycin every 4 hours over 24 hours, or 10 mg/kg of delafloxacin twice a day for 48 hours (*25*). On the day prior to sacrifice (D3), mice received two intraperitoneal injections of ATC 0.08 mg at 8-hours interval to activate the Trigger-Memory circuit. Mice were then sacrificed after the last dose of antibiotic (D4). Mice from the long treatment group received ciprofloxacin 10 mg/kg twice a day over 7 days. Urine was collected right before sacrifice during spontaneous micturition. Prostates and bladders were removed and homogenized in 1 mL of saline solution. Samples were then diluted and spread onto MH agar plates supplemented with kanamycin 25 µg/mL and 5-bromo-4-chloro-3-indolyl-β-D-galactoside (X-gal) 60 µg/mL and incubated for 24 hours. The numbers of CFU were counted and expressed as the number of CFU/mL or CFU/organ.

### *Ex vivo* prostate and bladder permeabilization test

Eight-week old C57BL/6 male mice were infected with 10^7^ CFU of UTI89+TM, NILS77+TM, or NILS69+TM and treated twice with ATC 0.08 mg intraperitoneally the day prior to sacrifice (D1). Mice were sacrificed at D2 post-infection. Prostates and bladders were aseptically removed and homogenized in 1 mL of saline solution. Homogenates were then separated in multiple conditions: incubated for with 0.025% Triton X-100 for 4 hours or 24h with antibiotics at the desired concentration (ciprofloxacin 1 µg/mL, cefotaxime 64 µg/mL, fosfomycin 30 µg/mL with G6P 25 µg/mL, delafloxacin 10 µg/mL). After incubation, samples were then centrifuged to prevent carry-over, washed, diluted, and spread on agar plates containing X-gal and kanamycin.

### Statistics

Statistical analyses and figure generation were performed using GraphPad Prism V11 (GraphPad Software, Inc.). Data are presented as mean ± SEM. For continuous variables, statistical significance was determined using non-parametric testing: the Mann-Whitney test for comparisons between two groups, and the Kruskal-Wallis test followed by Dunn’s multiple comparisons test for more than two groups. A p-value < 0.05 was considered statistically significant.

## REAGENT/RESSOURCE

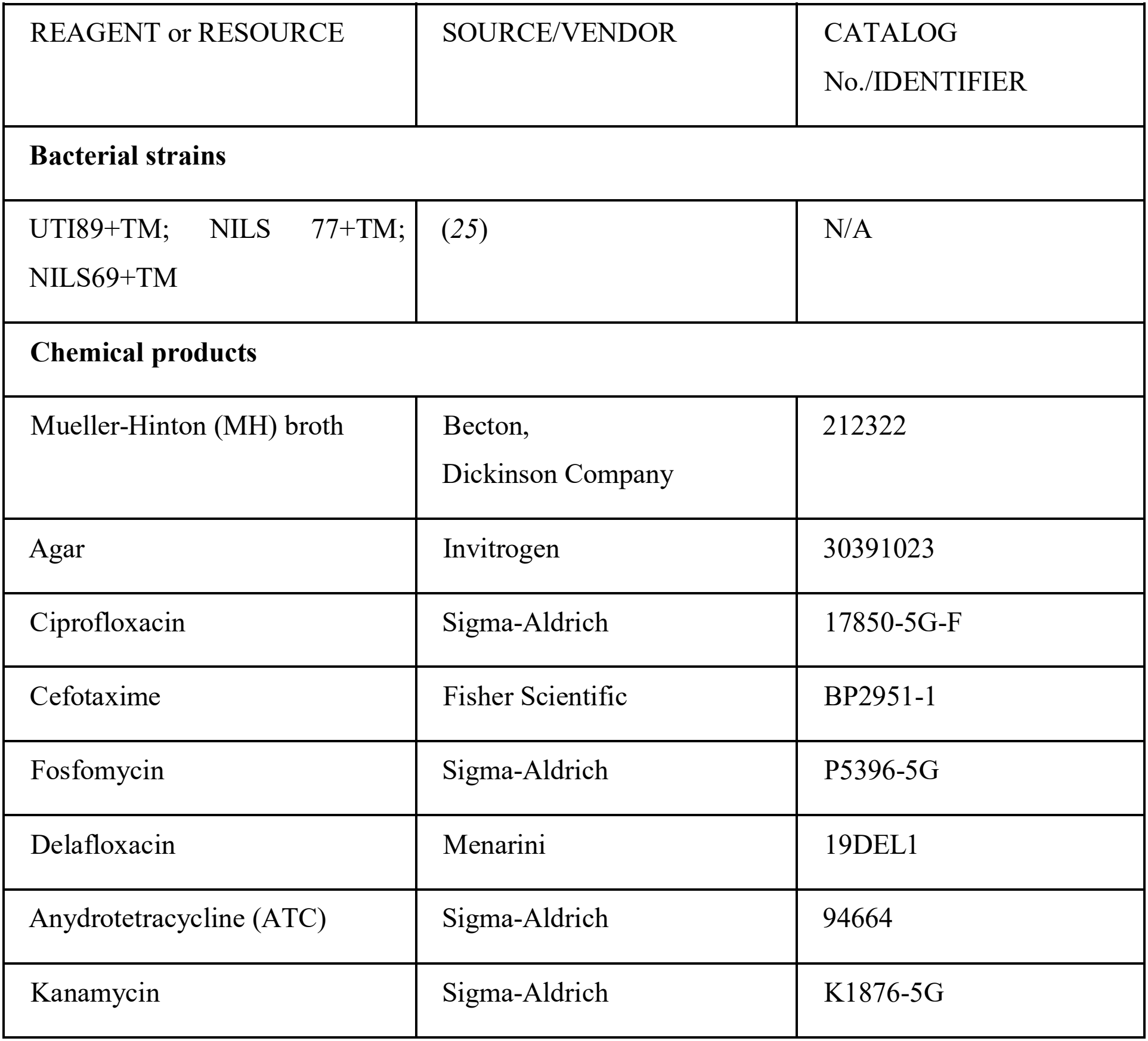
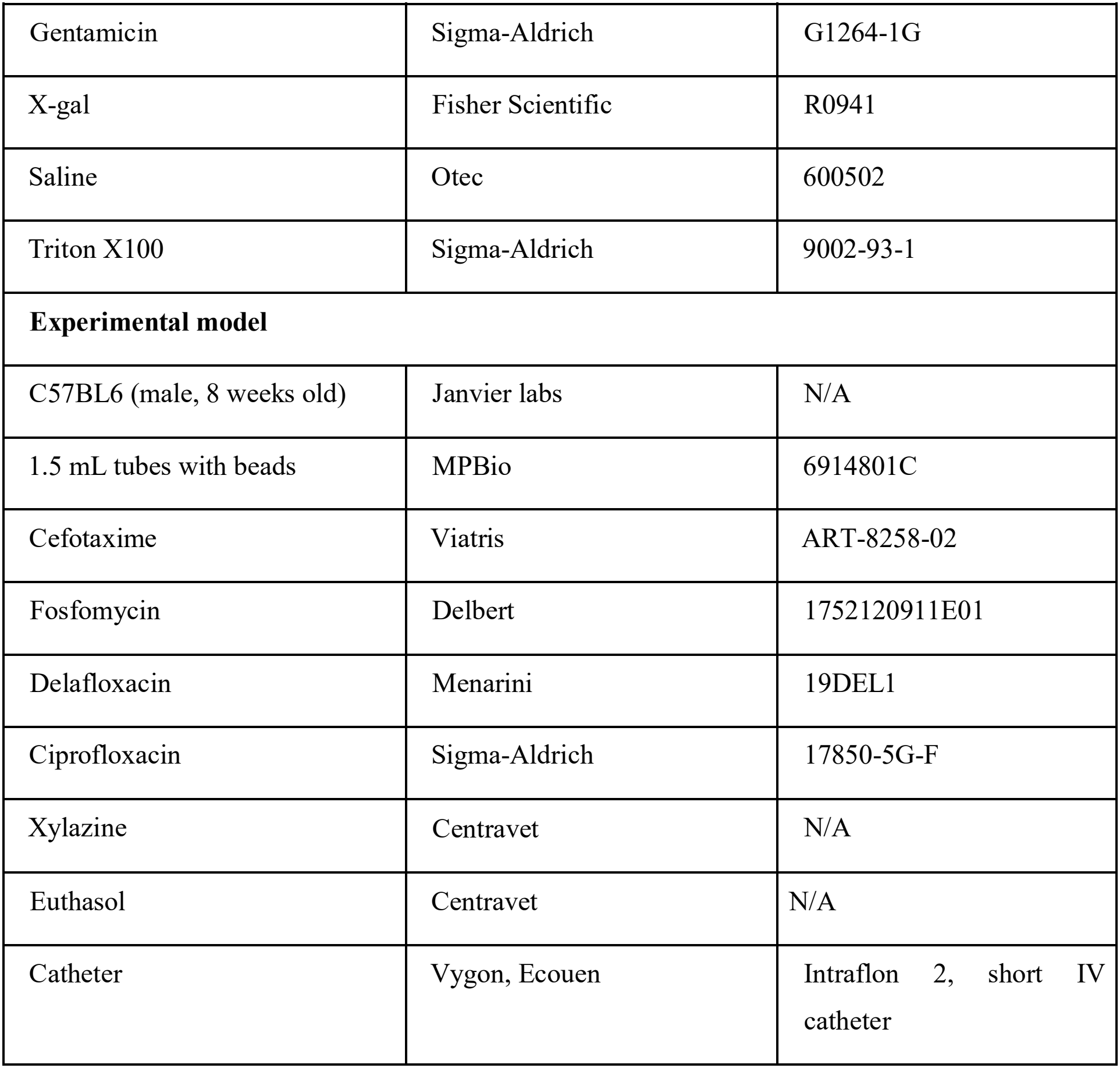

| REAGENT or RESOURCE | SOURCE/VENDOR | CATALOG No./IDENTIFIER |
|---|---|---|
| **Bacterial strains** |  |  |
| UTI89+TM; NILS 77+TM; NILS69+TM | (*25*) | N/A |
| **Chemical products** |  |  |
| Mueller-Hinton (MH) broth | Becton,<br>Dickinson Company | 212322 |
| Agar | Invitrogen | 30391023 |
| Ciprofloxacin | Sigma-Aldrich | 17850-5G-F |
| Cefotaxime | Fisher Scientific | BP2951-1 |
| Fosfomycin | Sigma-Aldrich | P5396-5G |
| Delafloxacin | Menarini | 19DEL1 |
| Anydrotetracycline (ATC) | Sigma-Aldrich | 94664 |
| Kanamycin | Sigma-Aldrich | K1876-5G |
| Gentamicin | Sigma-Aldrich | G1264-1G |
| X-gal | Fisher Scientific | R0941 |
| Saline | Otec | 600502 |
| Triton X100 | Sigma-Aldrich | 9002-93-1 |
| **Experimental model** |  |  |
| C57BL6 (male, 8 weeks old) | Janvier labs | N/A |
| 1.5 mL tubes with beads | MPBio | 6914801C |
| Cefotaxime | Viatris | ART-8258-02 |
| Fosfomycin | Delbert | 1752120911E01 |
| Delafloxacin | Menarini | 19DEL1 |
| Ciprofloxacin | Sigma-Aldrich | 17850-5G-F |
| Xylazine | Centravet | N/A |
| Euthasol | Centravet | N/A |
| Catheter | Vygon, Ecouen | Intraflon 2, short IV catheter |

## AKNOWLEDGMENTS

We thank Matthieu Rousseau for helping implement the prostatitis model. We thank the CRI (Centre de Recherche sur l’Inflammation) animal facility on the Bichat Campus. This work was supported by Agence Nationale de la Recherche under the Programme d’Investissements d’Avenir priority research program on antibiotic resistance, reference https://doi.org/10.67599/ANR-20-PAMR-0001 (IEM and MI) and Agence Nationale de la Recherche https://doi.org/10.67599/ANR-24-4616-01 (IEM). GC received a scholarship for a Master’s Internship from Assistance Publique Hôpitaux de Paris (2023-76-Cosson). The funders played no role in study design, data collection, analysis and interpretation of data, or the writing of this manuscript. Cartoons are created in BioRender https://biorender.com/h9a31sx.

## AUTHOR CONTRIBUTION

Conceptualization/methodology/design: IEM, AL, GC, AA, BF, MI and AH; Investigation: GC, AA, YY, SD, and IEM; Formal analysis: GC, AA, YY, SD, and IEM; Writing -original draft: GC and IEM; writing -review & editing: all authors.

