## Supplementary material for "Permeability barriers and bacterial recalcitrance enable *Escherichia coli* survival in a mouse prostatitis model": Figure Sup

Fig. S1.

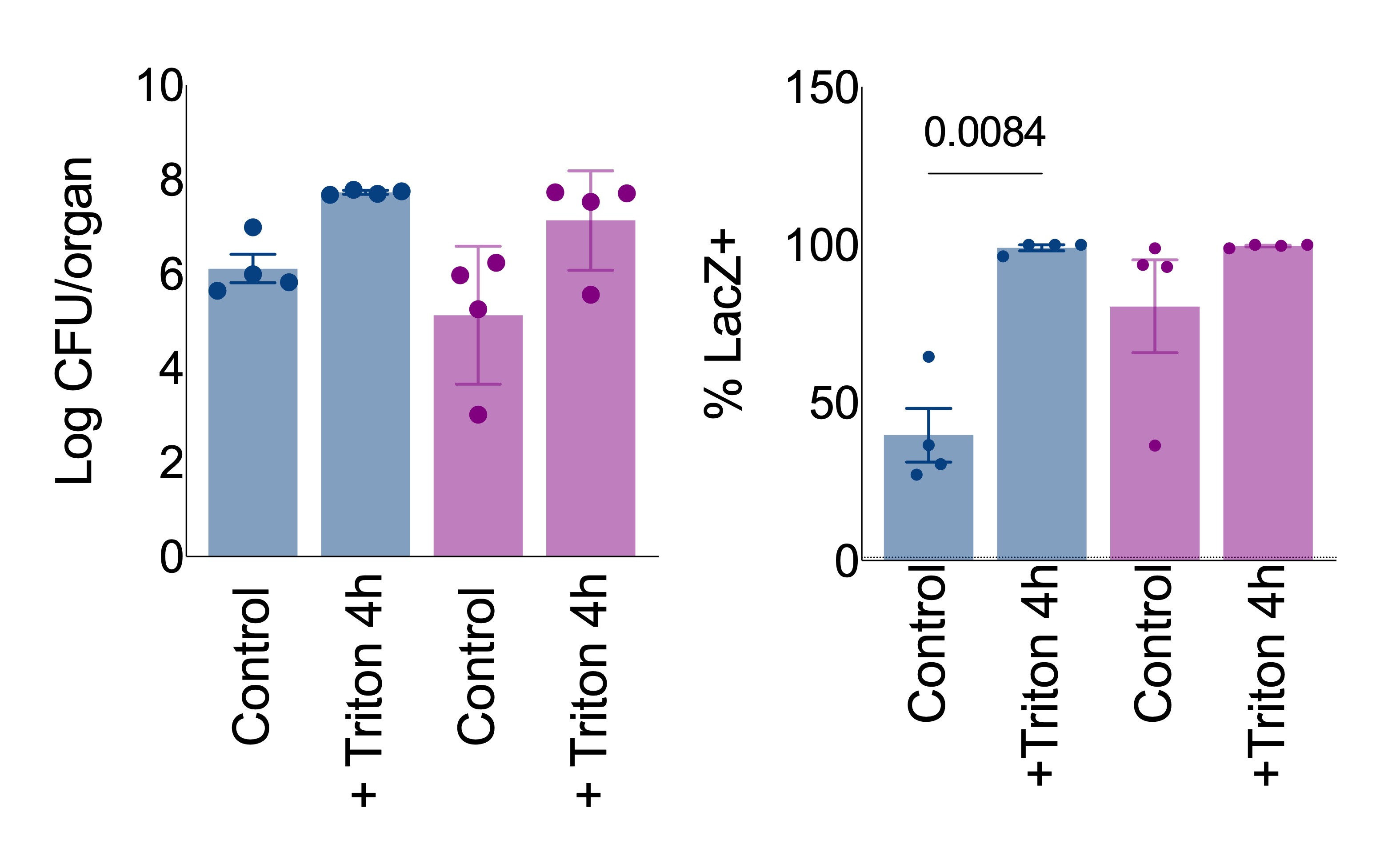

Fig. S1: Triton X-100 at 0.025% does not affect UTI89 survival. Eight-week-old male C57BL/6 mice were infected with 10^7^ CFU of UTI89+TM and sacrificed at D2. Prostates and bladders were homogenized. Initial total CFU were determined (control). These homogenates were incubated with 0.025% Triton X-100 for 4h and CFU were determined. Lines are means and bars are SEM. N =4 from one experiment. The number of dividing and non-dividing bacteria was counted, and the percentage of LacZ+ (dividing) bacteria was calculated. Kruskal-Wallis followed by Dunn’s multiple-comparisons test was performed and p-values <0.05 are represented.

**Fig. S2.**

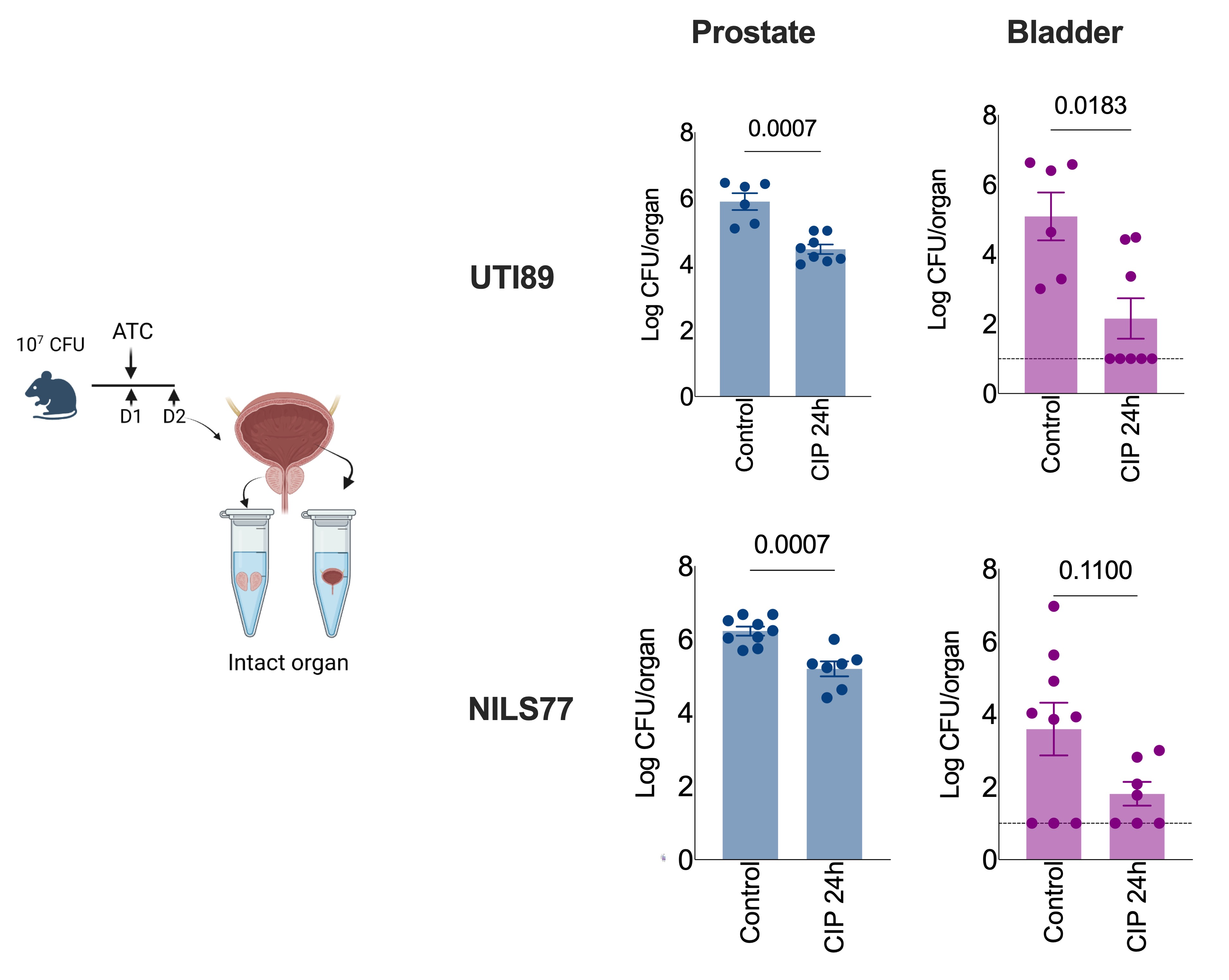

Fig. S2: Poor drug penetration sustains the UTI89 and NILS77 prostatic and bladder reservoirs after 24h of incubation with ciprofloxacin. (A) Eight-week-old male C57Bl6 mice were infected with 10^7^ CFU of the UTI89+TM or NILS77+TM strain and sacrificed at D2. Prostates (Blue) and bladders (Purple) were plated for initial total CFU (control) or incubated in saline with ciprofloxacin for 24 h, and CFUs were determined. Lines are means and bars are SEM. N ≥ 6 from 2 experiments. Black dotted lines represent the limit of detection (1 colony per 100 µL). Mann Whitney test was performed and p-values <0.05 are represented.
